# Primer-extension-based DMS probing of single-stranded DNA

**DOI:** 10.64898/2026.12.13.773738

**Authors:** Kathleen N. Monahan, Luiz F. M. Passalacqua

## Abstract

Primer-extension-based chemical probing is an important tool for experimentally defining RNA structure and interactions, but equivalent approaches for single-stranded DNA (ssDNA) remain comparatively underdeveloped. This disparity limits the validation and characterization of ssDNA molecules. Here, we developed a primer-extension-based dimethyl sulphate (DMS) probing method for analysis of ssDNA structure and molecular interactions *in vitro*. We screened DNA polymerases and reverse transcriptase (RT) enzymes and identified SuperScript III (SSIII) as a suitable enzyme for detecting DMS-induced modifications in ssDNA through reproducible, nucleotide-specific primer-extension stops. Parallel analysis of corresponding DNA and RNA substrates demonstrated that DMS modifications in both nucleic-acid types are comparable. We applied the method to three ssDNA aptamers to evaluate their structural organization and examine changes in nucleotide accessibility upon ligand binding. Together, these findings establish DMS probing coupled to primer extension as an accessible biochemical approach for investigations of ssDNA structures and interactions *in vitro*.

## INTRODUCTION

The non-coding biological and biotechnological functions performed by nucleic acids depend on specific secondary and tertiary structures(1–5). Unlike canonical duplex DNA, single-stranded DNA (ssDNA) can fold into complex structures analogous to those formed by RNA. However, ssDNA structures remain substantially understudied compared with RNA and proteins, limiting our understanding of their structure–function relationships. Although biochemical experimental analysis of RNA structure has advanced rapidly (6, 7), comparable approaches for interrogating ssDNA have progressed more slowly.

Chemical-based structure probing uses reagents to modify nucleotides according to their local accessibility and chemical environment. The resulting modification pattern provides experimental constraints that can be used to evaluate structural models and identify changes associated with molecular interactions (6, 7). Dimethyl sulphate (DMS) is among the most widely used chemical probes for RNA structure analysis and has been applied under diverse *in vitro* and cellular conditions (8–10). In conventional RNA probing at neutral pH, DMS primarily modifies the Watson-Crick faces of unpaired adenine (at N1) and cytosine (at N3), and guanosine (at N7) when accessible (10, 11).

In RNA, DMS probing and related chemical-probing methods have provided direct information on secondary and tertiary structures, folding transitions and interactions with proteins or small molecules. More recently, mutational-profiling and high-throughput sequencing approaches have enabled RNA structure to be examined transcriptome-wide and at single-molecule resolution (2-4). These methods have enabled RNA structure to be characterized across diverse biological contexts and experimental conditions, advancing our understanding of RNA folding, regulation and function.

The development of comparable methods for ssDNA has lagged behind. DMS has a long history in DNA research, but it has been used primarily for sequencing, mapping protein contacts and characterizing local features of duplex DNA (12–17). In classical DMS-based DNA footprinting, DMS-modified nucleotides are cleaved by piperidine, and the resulting fragments are resolved by denaturing polyacrylamide gel electrophoresis (PAGE) (12, 13, 17). A recent study used DMS probing and primer-extension to characterize Mg^2+^-dependent conformational changes in the 10–23 DNAzyme, demonstrating the potential of this approach for structural analysis of ssDNA (18). Primer extension provides an accessible, nucleotide-resolved readout of chemical modifications (10, 19). Modification-induced polymerase stops can be mapped and quantified, avoiding the chemical-cleavage step used in classical DNA footprinting. Comparing reactivity profiles across conditions can also reveal localized structural changes associated with molecular interactions.

Here, we developed a primer-extension-based DMS probing method for the *in vitro* analysis of ssDNA structure (**Fig. 1A**). This method combines DMS modification and primer-extension to measure nucleotide (adenine and cytosine) accessibility within folded ssDNA molecules. We first screened multiple commercially available DNA polymerases and reverse transcriptase (RT) enzymes for their ability to generate cDNAs from DMS-treated and untreated DNA templates. We then determined whether DMS modifications in ssDNA could be detected as reproducible primer-extension stops and compared the resulting profiles with those obtained from a corresponding RNA substrate. Finally, using three different aptamers as test cases, we applied the method to evaluate their proposed structural organization and changes in chemical accessibility associated with ligand addition. This workflow provides an accessible biochemical method to assist in biochemical and structural characterization of ssDNA structures.

**Figure 1.**
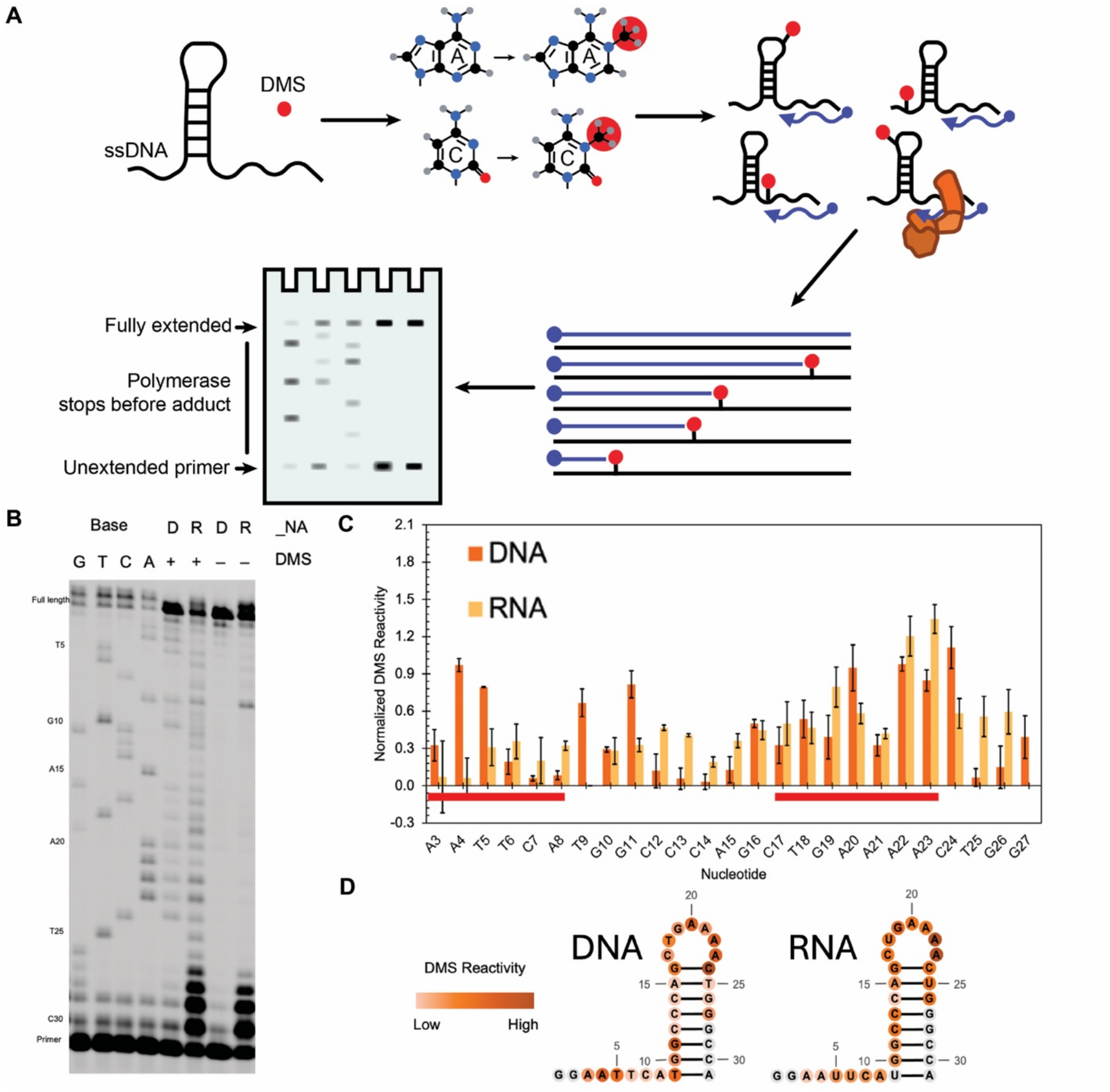
Primer-extension-based DMS probing of single-stranded DNA. **(A)** Schematic representation of the primer-extension-based DMS probing of single-stranded DNA workflow. RT enzyme in orange. **(B)** Representative denaturing PAGE gel showing primer-extension products generated from corresponding DNA (D) and RNA (R) templates treated with (+) or without (−) DMS. Sequencing ladders (G, T, C and A) were used to assign termination products to individual nucleotides. **(C)** Normalized DMS reactivities of DNA (dark orange) and RNA (light orange) at individual nucleotide positions. Red bars below the graph indicate predicted single-stranded regions. Error bars represent the standard deviation of three independent experiments. **(D)** Predicted secondary structures of the DNA and RNA substrates coloured according to their respective DMS reactivities, with darker orange indicating higher reactivity.

## MATERIAL AND METHODS

### Reagents and oligonucleotides

DNA oligonucleotides, including fluorescent labelled DNA, were purchased from Integrated DNA Technologies (Coralville, IA). Lambda nuclease, M-MLV RT, Induro RT, Sulfolobus DNA polymerase IV, Bst DNA polymerase large fragment, Bst 3.0 DNA polymerase, Klenow fragment (exo-), Vent (exo-) DNA polymerase, and Therminator DNA polymerase with their respective buffers were obtained from New England Biolabs (Ipswitch, MA). T4 polynucleotide kinase, Sequenase, SuperScript II, SuperScript III, SuperScript IV, and Dream Taq were purchased from Thermo Fisher Scientific (Waltman, MA). Proteinase K and DNase I were obtained from Vazyme (Nanjing, CN).

### In vitro RNA transcription

RNAs were transcribed from DNA oligonucleotides with T7 RNA polymerase, and purified by denaturing gel electrophoresis (10% polyacrylamide, 29:1 acrylamide:bisacrylamide; 0.5 × TBE, 7 M urea). After transcription, CaCl_2_ (1 mM final) and DNase I (0.1 U/µl final) were added to reactions and incubated at 37°C for 1 hr. Transcripts were purified by denaturing PAGE (10% polyacrylamide, 29:1 acrylamide:bisacrylamide; 0.5 × TBE, 7 M urea). Excised RNAs were eluted into 300 mM KCl from the gel and ethanol precipitated. RNAs were resuspended in nuclease-free water and stored at −20°C.

### 5′ phosphorylation of DNA

2.5 µM ssDNA was 5′ phosphorylated using 0.3 U/µL T4 polynucleotide kinase in 1x Buffer A (50 mM Tris-HCl pH 7.4, 10 mM MgCl_2_, 5 mM DTT, and 100 µM spermidine) and 1 mM ATP at 37 °C for 30 minutes. Reactions were stopped by heating to 75°C for 10 minutes. 5′-phosphorylated DNA was purified through phenol-chloroform extraction and subsequent ethanol precipitation from a 300 mM KCl solution. Purified DNA was resuspended in nuclease-free water and stored at −20°C.

### Polymerase screening

To test the ability of DNA polymerases on different templates, the manufacturer’s recommendations were followed for extension temperatures, heat-inactivation temperatures, buffer components, and enzyme amount. Reactions using different DNA polymerases contained 0.25 µM ssDNA or RNA template, 0.5 µM 5′ fluorescently labeled primer, and 0.5 mM dNTPs (each). All reactions had a final volume of 20 µL, had an extension time of 1 hr, and were done in triplicate on different days. For polymerases that are not thermostable (M-MLV, Induro, SSII, SSIII, SSIV, Klenow, Bst, Bst 3.0, and Sulfolobus), primer was heat annealed to the template in water before addition of enzyme (65°C for 5 min, then placed immediately on ice). Thermostable enzyme (Therminator, Vent, and DreamTaq) reactions were done under PCR-like conditions without cycling (95°C for 5 min, 55°C for 1 min, and 72°C for 1 hr). Because dNTPs chelate Mg^2+^, supplemental Mg^2+^ was added to reactions performed at dNTP concentrations above those recommended by the manufacturer, resulting in a final Mg^2+^ concentration of 5 mM (for Bst, Bst 3.0, Sulfolobus, Therminator, Vent, and DreamTaq). Once complete, all reactions were digested using 10 µg proteinase K per 20 µL reaction at 37°C for 30 min.

### Sanger sequencing ladders

Sanger sequencing was performed on 5′ phosphorylated DNA aptamers in 10 µL Sequenase reactions (0.25 µM aptamer, 0.5 µM 5′ fluorescently labeled primer, 30 µM dNTP (each), 8 µM ddNTP [one per reaction], 2% DMSO, 1x Sequenase buffer, and 0.25 U/µl Sequenase). Reactions were first heated to 90°C for 3 min, then 55°C for 2 min, and held at 70°C for 8 min (18). To remove the original template DNA, reactions were digested using 0.1 U/µL lambda nuclease in 1x lambda nuclease buffer at 37°C for 30 min, and to remove subsequent protein, reactions were subsequently digested with 10 µg proteinase K per 20 µL reaction at 37°C for 30 min.

### DMS modification and primer extension

5′ phosphorylated ssDNA aptamer or RNA were reacted with dimethyl sulphate (DMS) under physiological-like/SELEX-like conditions: 1 µM DNA/RNA, 40 mM Tris-HCl pH 7.4, 150 mM KCl, and 1 mM MgCl_2_. DNA or RNA was denatured at 85°C or 70°C respectively in the presence of varying amounts of its respective ligand and allowed to cool to room temperature for 5 min before addition of freshly diluted DMS (80 mM final) or an equal volume of ethanol. DMS and ethanol control reactions were incubated at room temperature for 5 min before quenching with DTT (0.5 M final) and cooling on ice. DNA or RNA was then ethanol precipitated and resuspended in nuclease-free water. These reactions were repeated in triplicate for each condition at different times.

DMS-reacted and ethanol control DNA or RNA was used as the template in 10 µl primer extension reactions using SSIII at 50°C for 1 hr (0.25 µM template, 0.5 µM 5′ fluorescently labelled primer, 0.5 mM dNTP (each), 5 mM DTT, 1x first strand synthesis buffer, and 10 U/µl SSIII). Reactions were also digested using lambda nuclease and proteinase-K in the same conditions as described above.

### Gel electrophoresis, imaging and quantification

Samples (fluorescently labelled) were mixed with an equal volume of formamide loading dye (50 mM EDTA, 90% formamide, bromophenol blue) and heated to 95°C for at least 5 min before loading. Samples were resolved on a 0.75 mm 10% denaturing PAGE and imaged using a Typhoon FLA 9500. Fluorescence intensity of individual bands and entire lanes on gels were quantified using ImageJ. In the DNA polymerase tests, processivity was calculated by dividing the intensity of the full-length band by the sum of intensities of the full length and premature termination products, and yield was calculated as the intensity of the full-length band divided by the intensity of the full lane (20). DMS reactivities for each base were calculated by measuring the intensity of the stop before incorporation of the complementary nucleotide for both the DMS-treated nucleic acid and ethanol control, taking the difference of the two, and then each base was normalized to the average of the top 10% of intensities with the top 2% of intensities removed from the average (21, 22).

## RESULTS

### Polymerase screening identifies engineered M-MLV RT (SSIII) for primer-extension-based DMS probing of ssDNA

Primer-extension-based structure probing methods requires a polymerase that efficiently generate cDNAs from untreated templates while generating detectable termination stop products at modified positions in DMS-treated templates. Although RTs are routinely used for RNA structure probing, their performance on structured ssDNA has not been systematically compared with that of DNA polymerases. Therefore, we screened a panel of commercially available DNA polymerases and RTs using corresponding ssDNA and RNA templates.

The DNA polymerases tested were the Klenow fragment (exo−), Bst DNA polymerase large fragment, Bst 3.0 DNA polymerase, Sulfolobus DNA polymerase IV, Therminator, Vent (exo−) and DreamTaq, and the RT enzymes tested were the M-MLV, Induro, SuperScript II, SuperScript III (SSIII), and SuperScript IV. Primer-extension reactions were performed using a Cy5 fluorescently labelled primer annealed to either the ssDNA or RNA template and were performed following the recommended manufacturer’s conditions, including the buffer and temperature conditions (**Material and Methods**). Extension products were resolved by denaturing PAGE, and polymerase performance was evaluated using two complementary measurements: yield, defined as the fraction of total lane intensity corresponding to full-length product, and processivity, defined as the intensity of the full-length product relative to the combined intensities of full-length and prematurely terminated products. Experiments were performed in triplicate.

The polymerases differed substantially in their ability to extend the two nucleic-acid templates and generate termination stop products at modified positions in DMS-treated templates. Several enzymes generated little or no full-length product, whereas others produced abundant full-length material together with varying levels of premature termination. These differences demonstrate that the ability to synthesize DNA and/or RNA does not by itself predict suitability for ssDNA structure probing. Among all polymerases, SSIII generated robust full-length products from the ssDNA template and displayed a favourable balance between extension yield, processivity, and primer-extension stops at DMS-modified positions. It also retained the practical advantage of supporting parallel analysis of RNA and DNA substrates within a common primer-extension framework. We therefore selected SSIII for subsequent DMS-probing experiments. Together, these results demonstrate that DMS modification and SSIII primer extension can be combined to identify chemically accessible positions within synthetic ssDNA.

Next, to benchmark the DMS probing in ssDNA, we performed parallel DMS probing of corresponding DNA and RNA molecules and compared the primer-extension stops at DMS-modified positions. DMS treatment produced reproducible primer-extension stops in both DNA and RNA (**Fig. 1B-D**). The resulting profiles revealed position-dependent differences in chemical accessibility rather than uniform modification across either sequence (**Fig. 1C,D**). When mapped onto the respective secondary structure, the reactivities provided experimental information regarding the accessibility of adenine and cytosine in both substrates, with regions expected to be single stranded showing an increased profile of DMS-modification, as expected.

### DMS probing provides experimental constraints for a cadmium-binding DNA aptamer

After establishing the ssDNA probing workflow, we applied it to synthetic DNA aptamers. These molecules provide useful test substrates because their proposed functions depend on sequence-specific folding and molecular recognition, yet their secondary structures are often based largely on computational predictions.

We first examined a cadmium-binding DNA aptamer with available 3D structure (23), PDB: 8GZL, in the absence and presence of cadmium. The aptamer structure shows a stem-loop where the Cd^2+^-binding loop adopts a compact, double-twisted conformation and the Cd^2+^ ion is mainly coordinated with the G20, C23 and G27 nucleotides (23) (using our numbering system) (**Fig. 2A**). DMS modification produced a nonuniform pattern of primer-extension stops across the aptamer sequence, demonstrating that individual adenine and cytosine residues differed in chemical accessibility, with resulting reactivities mapped onto the proposed secondary-structure model (**Fig. 2B-D**).

**Figure 2.**
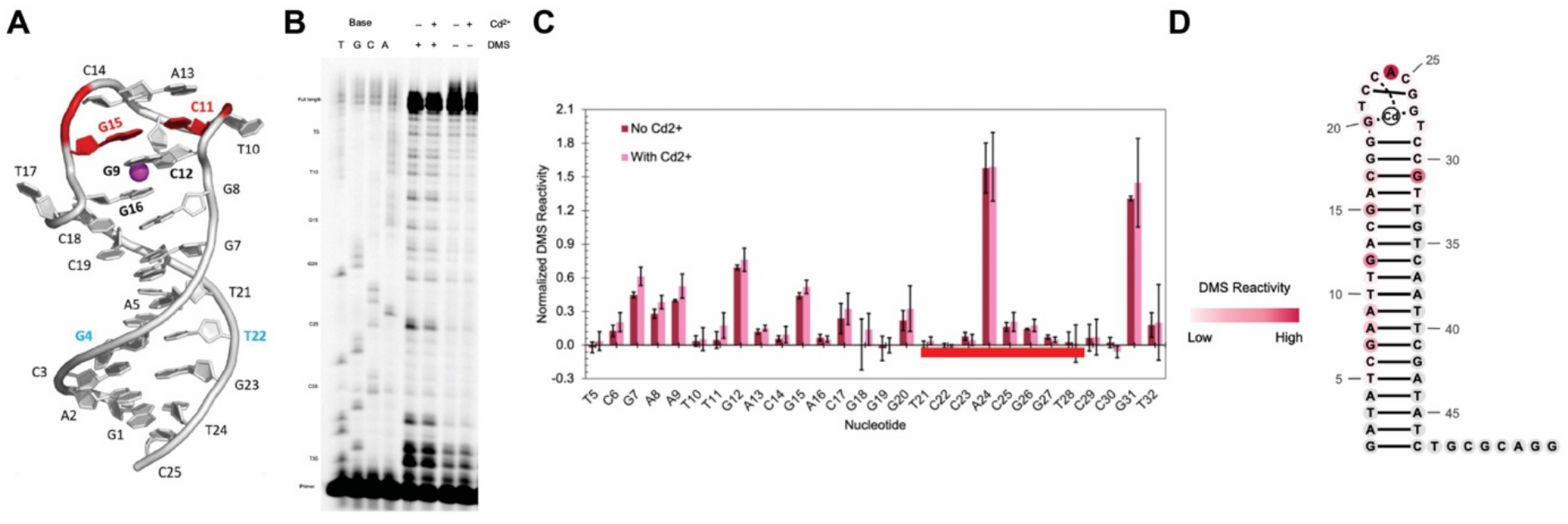
DMS probing of the cadmium-binding DNA. **(A)** Experimentally determined three-dimensional structure of the cadmium-binding DNA aptamer (PDB: 8GZL). The coordinated Cd^2+^ ion is shown as a purple sphere, and nucleotides involved in the metal-binding region are highlighted. **(B)** Representative denaturing PAGE gel showing primer-extension products generated from the aptamer treated with (+) or without (−) DMS in the absence (−) or presence (+) of Cd^2+^. Sequencing ladders (T, G, C and A) were used to assign termination products to individual nucleotides. **(C)** Normalized DMS reactivities of the cadmium-binding aptamer in the absence (dark pink) and presence (light pink) of Cd^2+^. The red bar below the graph indicates the Cd^2+^-binding loop region. Error bars represent the standard deviation of three independent experiments. **(D)** Secondary structure of the cadmium-binding aptamer coloured according to normalized DMS reactivities, with darker pink indicating higher reactivity. The Cd^2+^-binding site is indicated within the loop.

The highest reactive position was A24, an adenine in Cd^2+^-binding loop adopts that does not participate in any binding. Interestingly, when comparing the DMS profile with and without the addition of Cd^2+^, no broad or concentration-dependent changes were observed (**Fig. 2B-D**), suggesting that the aptamer is pre-folded without the divalent metal, and that its binding site does not change substantially upon binding. Alternatively, Cd^2+^ recognition may involve contacts that are not directly measured by DMS probing.

### DMS reactivity supports an organized structure for the Lettuce DNA aptamer

We next analysed the Lettuce DNA aptamer (24) as an additional structurally distinct ssDNA substrate with available 3D structure (25), PDB: 8FHX. Lettuce adopts a compact structure, formed by a complex 4-way junction where the four stems form two coaxial stacks that pack co-linearly to form a central G-quadruplex in which the fluorophore binds (25) (**Fig. 3A,B**). Results showed that DMS treatment revealed both highly reactive and weakly reactive positions, indicating differences in local nucleotide accessibility (**Fig. 3C-E**). The non-uniform DMS-reactivity pattern mapped onto the secondary structure showed consistency with an organized and structured ssDNA.

**Figure 3.**
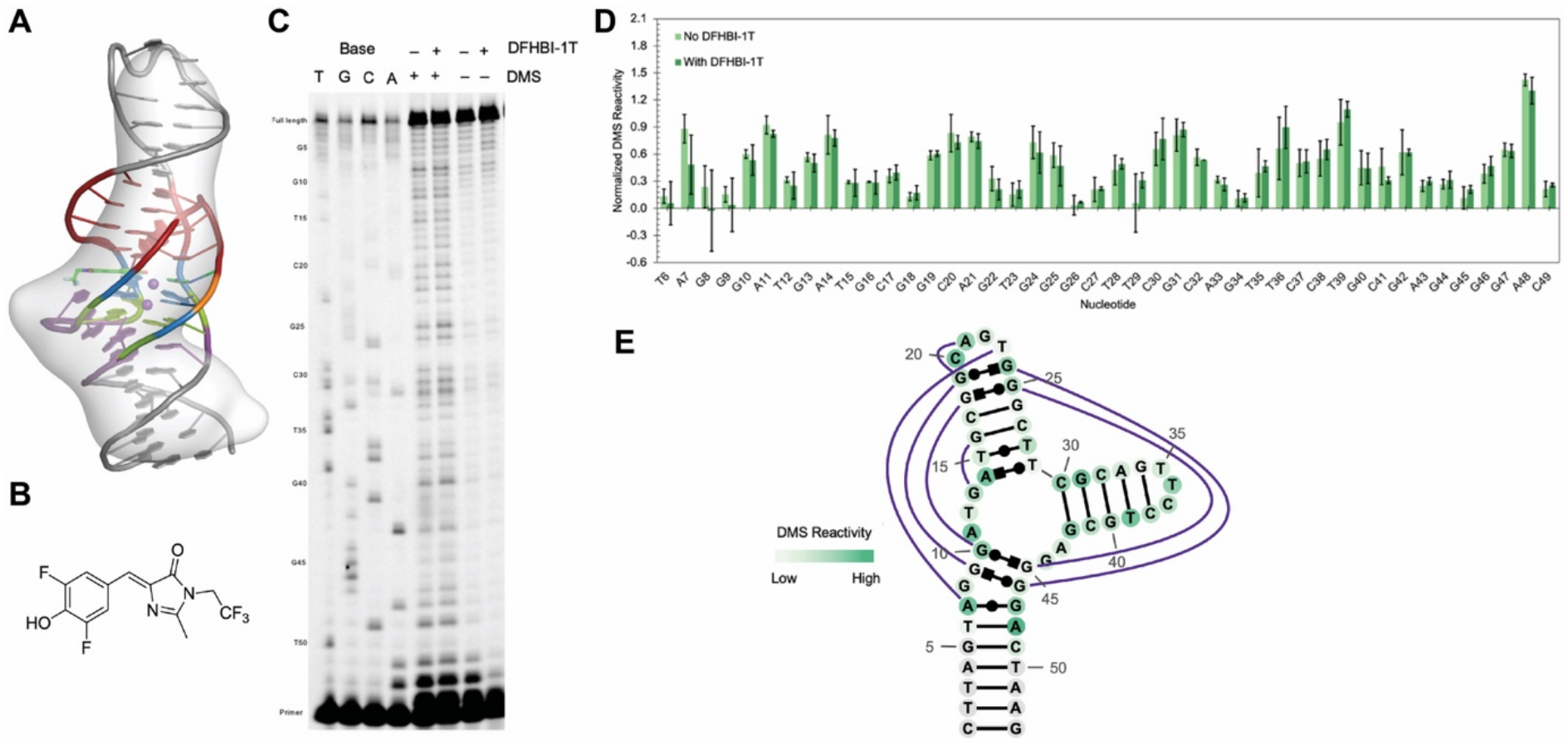
DMS probing of the Lettuce DNA aptamer. **(A)** Experimentally determined three-dimensional structure of the Lettuce DNA aptamer (PDB: 8FHX), showing its compact architecture and fluorophore-binding region. **(B)** Chemical structure of DFHBI-1T, the fluorogenic ligand recognized by the Lettuce aptamer. **(C)** Representative denaturing PAGE gel showing primer-extension products generated from the Lettuce aptamer treated with (+) or without (−) DMS in the absence (−) or presence (+) of DFHBI-1T. Sequencing ladders (T, G, C and A) were used to assign termination products to individual nucleotides. **(D)** Normalized DMS reactivities of the Lettuce aptamer in the absence (light green) and presence (dark green) of DFHBI-1T. Error bars represent the standard deviation of three independent experiments. **(E)** Secondary structure of the Lettuce aptamer coloured according to normalized DMS reactivities, with darker green indicating higher reactivity. Long-range interactions within the aptamers are connected in purple.

Next, we compared Lettuce’s DMS profile with and without the addition of DFHBI-1T, the fluorophore that the aptamer binds. No broad or concentration-dependent changes were observed, confirming that the Lettuce DNA aptamer is pre-folded without the ligand (**Fig. 3C-E**), as previously reported (25). We also did not detect any changes in the binding site, suggesting that accessibility doesn’t change meaningfully with or without the ligand, or that recognition may involve contacts that are not directly measured by DMS probing. These data provide biochemical support for the proposed folding of the Lettuce DNA aptamer.

### DMS probing detects ligand-associated accessibility changes in a quinine-binding DNA aptamer

As a third test case, we examined a quinine-binding DNA aptamer (26) with no in the absence and presence of quinine. In this case, there is no available 3D structure, and we used the reported secondary structure (26) as model for our investigation (**Fig. 4A, B**). Results showed meaningful differences in nucleotide accessibility when mapping the DMS reactivities onto the proposed secondary structure model (**Fig. 4C-E**). In the presence of quinine, the profile of DMS modification seems to agree with the proposed model, with higher reactivity at the internal loop and apical loop regions.

**Figure 4.**
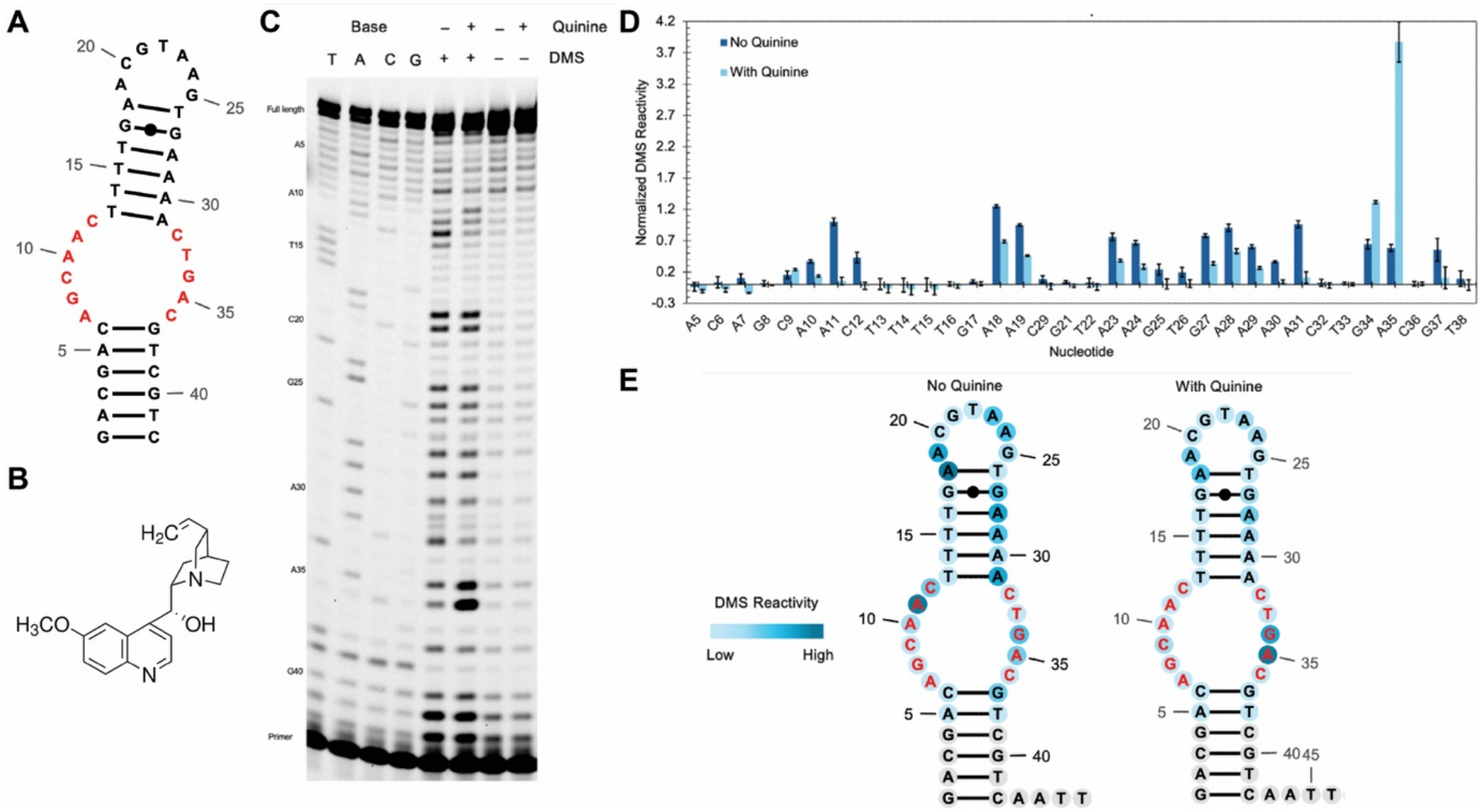
DMS probing of the quinine-binding DNA aptamer. **(A)** Reported secondary-structure model of the quinine-binding DNA aptamer, highlighting the proposed ligand-binding internal loop (red). **(B)** Chemical structure of quinine. **(C)** Representative denaturing PAGE gel showing primer-extension products generated from the quinine-binding aptamer treated with (+) or without (−) DMS in the absence (−) or presence (+) of quinine. Sequencing ladders (T, A, C and G) were used to assign termination products to individual nucleotides. **(D)** Normalized DMS reactivities of the quinine-binding aptamer in the absence (dark blue) and presence (light blue) of quinine. Error bars represent the standard deviation of three independent experiments. **(E)** Secondary-structure models of the quinine-binding aptamer coloured according to normalized DMS reactivities in the absence (left) and presence (right) of quinine, with darker blue indicating higher reactivity.

Next, we performed the same analysis in the ligand-free aptamer (**Fig. 4B**). Interestingly, several differences in the pattern and intensity of DMS reactivity. In the absence of quinine, increased accessibility of adenines A28–A31 suggested that the proposed P2 stem is destabilized or incompletely formed. We also observed several changes in reactivity in the internal loop region, the supposed quinine binding pocket. In this region, reactivity profiles revealed both increased and decreased nucleotide accessibility following addition of quinine. Positions that became less reactive may reflect ligand-induced protection and positions with increased reactivity may represent nucleotides that become exposed as a result of local structural reorganization. These changes were localized rather than global, consistent with quinine stabilizing or redistributing existing aptamer conformations rather than causing complete refolding of the molecule.

The observed differences provide biochemical evidence that quinine addition alters the local environment of specific nucleotides in the aptamer. Integration of these results with binding measurements and targeted mutagenesis will be important for distinguishing direct recognition determinants from secondary conformational effects.

## DISCUSSION

Chemical-based structure probing has transformed RNA structural analysis, but comparable methods for ssDNA remain relatively underdeveloped. Here, we established a primer-extension-based DMS probing method for the in vitro characterization of ssDNA structure and molecular interactions. By systematically comparing commercially available DNA polymerases and RTs, we identified SuperScript III (SSIII) as a suitable enzyme for detecting DMS-induced modifications in ssDNA. Parallel analysis of DNA and RNA demonstrated that modification-dependent primer-extension stops could be resolved and quantified using a common experimental workflow, providing a practical foundation for ssDNA structural probing.

Application of this method to three structurally distinct DNA aptamers demonstrated its utility for evaluating predicted structures and investigating ligand-dependent changes in nucleotide accessibility. The cadmium-binding (23) and Lettuce (25) aptamers, both of which have experimentally determined three-dimensional structures, exhibited nonuniform DMS-reactivity profiles consistent with their structural organization. Notably, neither aptamer showed substantial changes in DMS reactivity upon ligand addition. These observations are consistent with both aptamers adopting substantially preorganized conformations, although localized rearrangements or interactions involving nucleotides not effectively interrogated by DMS cannot be excluded.

In contrast, the quinine-binding aptamer (26), for which no experimentally determined three-dimensional structure is available, exhibited pronounced ligand-dependent differences in DMS reactivity. In the absence of quinine, increased accessibility of adenines A28–A31 suggested that the proposed P2 stem is destabilized or incompletely formed. Quinine addition reduced accessibility in this region and altered reactivity within the proposed binding pocket, consistent with ligand-associated stabilization or reorganization of the aptamer structure. These findings illustrate how DMS probing can provide experimental constraints for evaluating secondary-structure models and identifying regions involved in ligand-dependent conformational changes.

An important distinction is that DMS reactivity reflects local nucleotide accessibility rather than base pairing or direct molecular contacts. Changes in reactivity may result from altered base pairing, stacking, tertiary interactions or redistribution of conformational ensembles. Furthermore, conventional DMS probing primarily detects accessible adenines and cytosines, limiting its ability to characterize interactions involving other nucleotides. Consequently, DMS-derived structural information is most informative when interpreted alongside available structural models and complementary biochemical measurements. Recent studies have demonstrated that DMS probing under mildly alkaline conditions can interrogate all four nucleotides in RNA (27). Although this approach remains to be validated for ssDNA, it could potentially expand nucleotide coverage and improve the structural information obtained with our method. Nevertheless, the contrasting responses observed among the three aptamers demonstrate the value of the method for distinguishing relatively stable accessibility profiles from ligand-responsive structural regions.

The approach also offers practical advantages for the characterization of ssDNA, particularly by enabling nucleotide-resolved detection of DMS modifications without chemical strand cleavage. The workflow uses commercially available reagents and standard laboratory instrumentation, providing an accessible alternative to more resource-intensive structural approaches. Although gel resolution, intrinsic polymerase termination and incomplete nucleotide coverage impose limitations, the method is particularly suited to the biochemical characterization of defined ssDNA sequences under controlled in vitro conditions.

Together, our findings establish primer-extension-based DMS probing as a practical method for experimentally evaluating ssDNA structures and their responses to molecular interactions. Beyond the aptamers examined here, this approach should be applicable to other structured ssDNA molecules, including DNAzymes and engineered DNA sensors, as well as to the characterization of DNA–protein interactions in vitro. By comparing nucleotide accessibility in the presence and absence of a protein, the method could help identify regions protected or structurally altered upon protein binding. Such applications would provide experimental constraints that complement computational structure prediction and functional characterization.

## DATA AVAILABILITY

Data not available in the manuscript can be provided upon requested.

## SUPPLEMENTARY DATA

No Supplementary Data available in this version.

## AUTHOR CONTRIBUTIONS

Luiz F. M. Passalacqua: Conceptualization, Supervision, Formal analysis, Methodology, Validation, Writing. Kathleen N. Monahan: Formal analysis, Methodology, Visualization, Writing.

## ACKNOWLEDGEMENTS

We thank all members of the Passalacqua lab and Dr. Anthony Mustoe for discussions. We also thank Lana Heganovic for helping initial experiments.

